# Dietary serine and glycine depletion alters aged skeletal muscle macrophage composition during early regeneration

**DOI:** 10.64898/2026.12.08.772288

**Authors:** Ryan Dannemiller, Angad Yadav, Kaleen Lavin, Shelby Rorrer, Wenxia Ma, Merry-Lynn McDonald, Matthew Alexander, Anna E. Thalacker-Mercer

## Abstract

Serine and glycine (ser/gly) are nutritionally non-essential amino acids required for protein synthesis, metabolism, and cellular processes. Our lab determined that ser/gly are required for skeletal muscle regeneration; however, endogenous ser/gly declines with age. Others demonstrated that dietary ser/gly depletion impacts the inflammatory response following infection. Recognizing the immune and inflammatory response necessary for regeneration, our objective was to determine whether a disruption in the immune and inflammatory responses occurs after injury in aged mice fed a ser/gly depleted diet. Aged female C57BL/6N mice were randomized to either a ser/gly control (SG_CNT_) or ser/gly depleted (SG_DEP_) diet, with young mice fed the SG_CNT_ serving as an age comparison. After four weeks of diet acclimation, injury was induced with an intramuscular cardiotoxin injection. Muscle was collected prior to, and throughout early regeneration and the immune response was analyzed using bulk RNA sequencing (RNAseq), spatial transcriptomics, immunofluorescence and qPCR. Total glutathione in muscle and serum was measured with a kit. We identified that dietary ser/gly is required for regulating immune cell composition and inflammation prior to and during early regeneration. RNAseq and spatial transcriptomics revealed an overactivation of the immune system at 3 days post injury, driven by an M2 macrophage and anti-inflammatory cytokine response. Prior to injury, an immunosuppressive phenotype characterized by reduced cytokine levels was seen, which coincided with reduced glutathione levels. This study demonstrates that ser/gly depletion impacts immune cell composition and inflammation prior to and throughout early regeneration in aged mice.

## Introduction

Age-related decline in skeletal muscle mass, strength, and function (i.e., sarcopenia) and subsequent skeletal muscle remodeling (e.g., gain of adipose and fibrotic tissues) are consequences of advancing age [1]. Although the causes are multifactorial, impaired muscle regeneration is a contributing factor [2]. Skeletal muscle regeneration is a coordinated process in which resident muscle stem cells activate, expand, and commit to the muscle lineage (i.e., muscle progenitor cells [MPCs]). MPCs further differentiate into myocytes and fuse into multinucleated myofibers [3]. In mice, regeneration occurs in three phases: immune cells infiltrate, stem cells activate and MPCs differentiate, and myofibers mature and/or tissue remodels [4, 5].

Muscle regeneration is orchestrated largely by the immune system. After injury, the complement system and resident mast cells trigger inflammation and recruit resident macrophages to the injury [6–8]. These cells secrete pro-inflammatory cytokines to recruit non-resident pro-inflammatory macrophages (M1) and T cells [8–10]. As regeneration progresses, the macrophage population shifts to an anti-inflammatory (M2) population that reduce inflammation and promote stem cell differentiation and myofiber repair/formation [10, 11]. The magnitude and timing of this response is influenced by several factors, including aging and nutrient availability [12, 13].

Previous studies demonstrated impaired cellular responses with reduced availability of the nutritionally non-essential amino acids serine (ser) and/or glycine (gly) [14]. Importantly, for understanding the impact of ser/gly availability for regeneration, in mice, dietary ser depletion impaired T cell responses to infection, which persisted after ser repletion [15]. We demonstrated that dietary ser/gly depletion, in aged mice (20-22 months), impaired stem cell responses and regeneration [14]. As we [14] and others [16] observed, cellular responses to ser/gly availability could be driven by glutathione availability. However, whether ser/gly availability alters immune and inflammatory responses during skeletal muscle regeneration, particularly in aging, is unknown.

To address this knowledge gap, this study identified dietary ser/gly alters the immune response to injury in aged mice. Depletion produced a robust anti-inflammatory response at 3 days post injury (dpi), and before injury, an immunosuppressive phenotype marked by reduced cytokine expression and glutathione levels. These findings suggest that ser/gly availability is required for maintaining the immune response before and during early regeneration.

## Methods

### Animals and housing conditions

This study was approved by the Institutional Animal Care and Use Committee (IACUC NO. 22337) at the University of Alabama at Birmingham (UAB). Young (4-6 mo) and aged (20-22 mo) female C57BL/6N mice were obtained from the National Institute of Aging (NIA) mouse colony at Charles River. After arriving at UAB, the mice acclimated to the facility for one week.

### Dietary Intervention

After facility acclimation, aged mice were randomized to one of two AIN93G *ad libitum* diets: a ser/gly control diet (SG_CNT_) or a ser/gly depleted diet (SG_DEP_). The SG_CNT_ diet contained 9.4 g/kg ser and 3.1 g/kg gly, and the SG_DEP_ diet contained 0.0 g/kg of ser and 0.0 g/kg gly [14]. Diets were isonitrogenous and isoenergetic to each other. The mice acclimated to the diet for four weeks (28 days) before receiving a skeletal muscle injury (described below). Mice were maintained on their diet until euthanization. Food was provided to each cage, on the same day, weekly (5g per number of mice in cage the per day), remaining food was weighed, and intake per mouse was calculated: *(food given g – food remaining g) / number of mice in cage = food intake (g) per mouse*. Young mice were fed the SG_CNT_ to serve as an age comparison for the duration of the study. Body weight was measured weekly.

### Injury and tissue collection

To induce skeletal muscle injury, both tibialis anterior (TA) muscles were injected with cardiotoxin (10 μl per leg) [17]. Mice were euthanized at: 0 (pre-injury), 3, 5, and 14 dpi (**Figure 1A**). For each mouse, one TA was flash frozen in liquid nitrogen for molecular assays, while the contralateral TA was embedded in optimal cutting temperature (OCT) mounting medium with tragacanth gum and slow-frozen in liquid nitrogen-cooled isopentane for histology and spatial transcriptomics. Blood was collected from the carotid arteries and the jugular veins after decapitation; allowed to coagulate for at least 30 minutes; and centrifuged for serum collection, which was at -80 °C.

**Figure 1:**
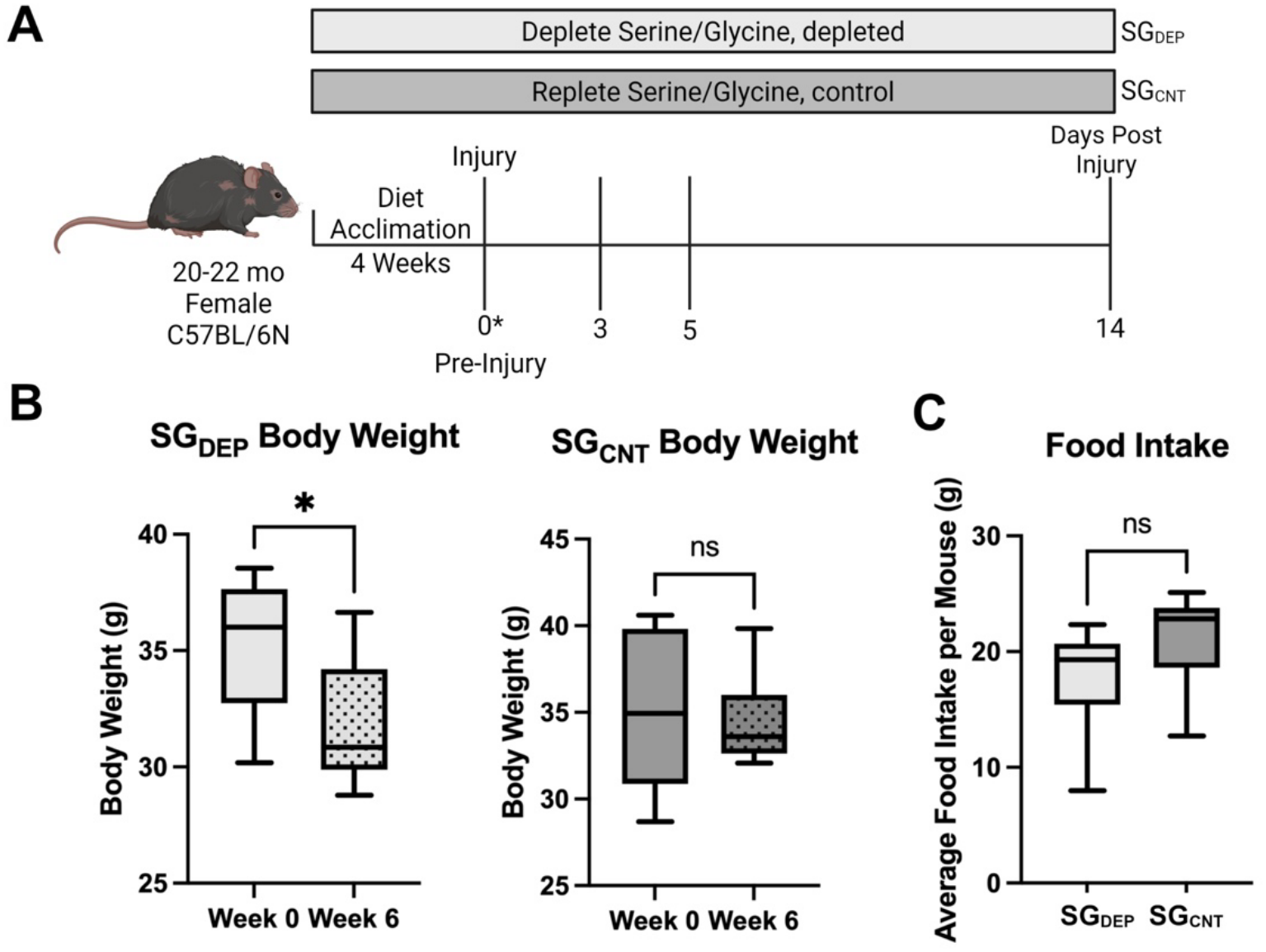
Ser/Gly restriction reduces body weight in aged mice independent of food intake after injury. A) Schematic of experimental timeline. Aged (20-22 mo) female C57BL/6N mice were acclimated to the ser/gly depleted (SG_DEP_) or the ser/gly control (SG_CNT_) diet for 4 weeks prior to injury. The mice were maintained on their respective diet through 14 days post injury (dpi). Injury was induced at 0 dpi (indicated by asterisk). B) Body wight at week 0 compared to week 6 in the SG_DEP_ mice (left, solid) and the SG_CNT_ mice (right, dotted). (*indicates significant difference between body weight at 0 and 6 weeks, p < 0.05, ns indicates not significant). C) Average food intake per mouse in the SG_DEP_ mice compared to the SG_CNT_ mice. (ns indicates not significant).

### Bulk RNA sequencing

Bulk RNA sequencing (RNAseq) was performed to identify how dietary ser/gly availability alters gene expression at 3 dpi. RNA was isolated from flash frozen 3 dpi TAs from n=4 mice per diet using TRIzol and cleaned using the RNeasy Fibrous Tissue Clean-Up kit (Qiagen, 74704). Quantity and quality were assessed using a Qubit fluorometer. RNA with a RIN score between 8 to 10 was sequenced at the Translational Genomics Institute (TGen, Phoenix, AZ). Long RNA libraries were prepped, and next generation sequencing was performed, as previously described [18]. The FASTQ files were aligned to the mouse reference genome, and the gene-level counts were generated for each sample. Counts were used to determine differentially expressed genes (DEGs) between the SG_DEP_ and the SG_CNT_ groups, using the *limma* package [19]. Genes were considered differentially expressed at a p-value <0.05. The top 200 DEGs, ranked by p-value were analyzed using Enrichr to determine enriched cell type signatures [20].

### Cytokine levels

To confirm the predicted changes in the immune response, cytokine gene expression was quantified in TAs collected at 0, 3, and 14 dpi from n=3 mice per diet, using real-time qPCR (qPCR). RNA was isolated and cleaned as described above. RNA quantity and quality were assessed using a NanoDrop spectrophotometer. Complimentary DNA (cDNA) was synthesized using the Applied Biosystems High-Capacity cDNA Reverse Transcription Kit RT-PCR (Applied Biosystems, 4368814) and amplified using the Applied Biosystems SYBR™ Green Universal Master Mix (Applied Biosystems, A25742). *Il6*, *Tnfa*, *Il4*, *Il10*, and *Gata3* were measured, and the relative expression was calculated using the 2^-ΔΔCt method, with *Gapdh* as the reference gene (**Table 1**).

**Table 1:**
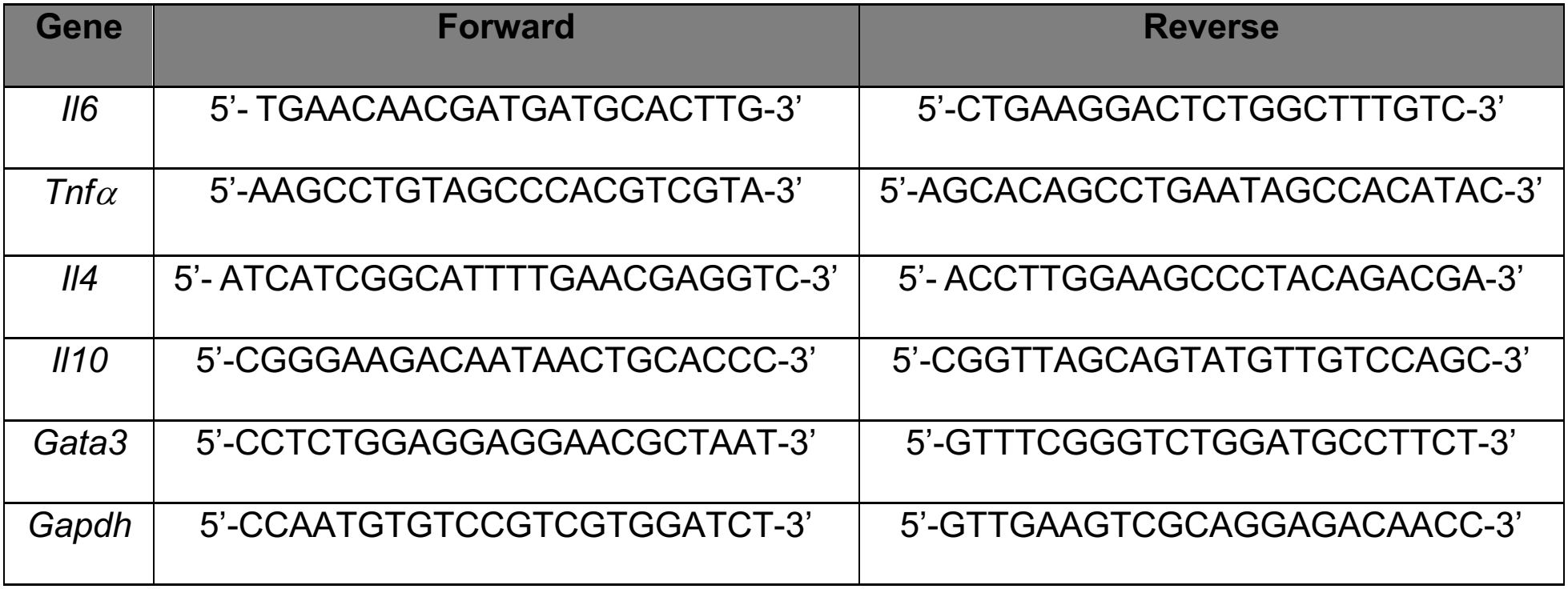
qPCR Primers.

### Spatial transcriptomics

Spatial transcriptomics was used to identify the localization and density of macrophage transcripts within the area injury at 3 dpi. OCT-embedded, flash-frozen TAs from 3 dpi, n=3 mice per group were sectioned at 10 µm thickness onto Xenium slides (10x Genomics). Fresh-frozen sections were processed using the pre-designed Xenium Prime 5K Mouse Pan Tissue & Pathways Panel (10x Genomics; 5,006 targeted genes). Tissue preparation followed the manufacture’s Xenium In Situ – Fresh Frozen Tissue Preparation Handbook (CG000579). Sections were fixed, permeabilized, and hybridized with the gene-specific probe panel, followed by probe ligation, rolling circle amplification, and background fluorescence quenching, using the Xenium In Situ platform according to the manufacture’s protocols (CG00579, CG000760). Samples were loaded onto the Xenium Analyzer for imaging-based in situ decoding of transcripts at single-cell resolution. On-instrument analysis, including cell segmentation and gene-count matrix generation, was performed using Xenium Onboard Analysis (10x genomics). Downstream analyses, including transcript density and localization analysis, were performed using the Xenium Explorer version 4.1.1. The following transcripts were specifically examined: *Cd68* (pan-macrophage)*, Cd86* (pro-inflammatory macrophage), and *Cd163* (anti-inflammatory macrophage).

### Immunofluorescence and cell counting

To capture macrophage infiltration after the cytokine upregulation at 3 dpi, CD68+ macrophages were quantified at 5 dpi (n=3 per diet). TA sections (10 µm) were stained for CD68 (Invitrogen, MA5-13324, 1:100) and laminin (Millipore Sigma, L9393, 1:250), with DAPI as a nuclear marker, and imaged at 60x on a Nikon confocal microscope. Images were taken at the injury site, identified by centrally located nuclei [21].

CD68+ macrophages were manually quantified using DotDotGoose version 1.7.0., an open-source image annotation tool for counting objects in biological images. Images were randomized and blinded prior to quantification. Merged fluorescence microscopy channels were loaded into DotDotGoose, and brightness and contrast were adjusted. Individual puncta (CD68+ cells) were manually counted using the point annotation tool. Counts were normalized by tissue surface area.

### Glutathione Content

Previous studies linked an immunosuppressive phenotype to low glutathione levels. To determine if this was present in the SG_DEP_ diet, glutathione content of TAs and serum was measured using the Cayman Chemical Glutathione Assay Kit (Cayman Chemical, 703002). Flash frozen 0 dpi TAs (n=4 mice per diet) were pulverized in 5 parts per tissue of the GSH MES buffer provided. The samples were centrifuged, and the supernatant was removed and deproteinized in an equal volume of metaphosphoric acid. 4M triethanolamine was added to the supernatant to neutralize the pH. The deproteinization was performed on serum collected from the same mice. Each 50 μl sample was combined with 150 μl of the assay cocktail containing 200 mM MES buffer, 50 mMphosphate, 1 mM EDTA, 0.4 U/mL glutathione reductase, 0.1mM NADP, and 0.2 mM 5,50-dithio-bis-2-nitrobenzoic acid. Glutathione levels were measured using spectrophotometry at a wavelength of 410 nm.

### Gene expression analysis of public Duchenne muscular dystrophy microarray dataset

To compare our findings to human Duchenne muscular dystrophy (DMD), a publicly available microarray dataset by Kunkel et al. was obtained from the Gene Expression Omnibus (GEO; accession GDS563) [22]. This dataset includes quadricep biopsies from twelve DMD patients and twelve unaffected controls, the GeneChips were scanned using the Affymetrix/Hewlett Packard Gene Array Scanner, and the raw data was processed using the Affymetrix GeneChip version 5.0 software (MAS5.0). Normalized expression values were used to compare macrophage markers (CD68, CD86, CD163) and glutathione biosynthesis genes (CBS, CTH, GCLC, GSS).

### Statistics

Statistical analyses were performed using GraphPad Prism v10.3.1. Data are presented as mean ± SD. Two-group comparisons (SG_DEP_ vs. SG_CNT_, DMD vs. unaffected, aged vs. young SG_CNT_) used Welch’s t-test/Mann-Whitney test. For bulk RNA sequencing, DEGs between diet groups at 3 dpi were identified using the limma package. Genes were considered significantly differentially expressed at a p-value (FDR, Benjamini-Hochberg correction) < (0.05) and log2 fold change>1. Enrichr analysis of the top 200 DEGs used (Enrichr’s built-in Fisher’s exact test/enrichment statistic) to determine significantly enriched cell-type signatures (p<0.05). For spatial transcriptomics density and M2:M1 ratio, were assessed using Wilcoxon rank-sum test. For the public DMD microarray dataset, gene expression was compared between DMD patients and unaffected controls using a Welch’s t-test/Mann-Whitney test. Statistical significance was set at p<0.05.

## Results

### Dietary ser/gly restriction reduced body weight in aged mice independent of food intake

To determine whether SG_DEP_ affects body weight in aged mice, we measured body weight weekly. The baseline weight (week 0) was compared to the weight at the end (week 6) of the dietary intervention (**Figure 1A-1B**). Aged mice on the SG_DEP_ diet exhibited a significant reduction in body weight from week 0 to week 6 (**Figure 1B**). In contrast, aged mice on SG_CNT_ diet showed no significant change (**Figure 1B**). Average food intake per mouse did not differ significantly between SG_DEP_ and SG_CNT_ aged groups (**Figure 1C**), suggesting that reduced body weight in SG_DEP_ aged mice was not driven by food intake, but likely reflects a metabolic consequence of ser/gly depletion.

To determine whether the stable weight observed in aged SG_CNT_ mice reflected an age-related plateau in growth or a diet-specific effect, we assessed body weight and food intake in SG_CNT_ young mice (**Supplementary Figure 1**). Unlike aged SG_CNT_ mice, young SG_CNT_ mice showed a significant increase in body weight from week 0 to week 6, consistent with ongoing growth in younger animals (**Supplementary Figure 1A**). Food intake was also significantly higher in aged compared to young mice (**Supplementary Figure 1B**).

### Dietary ser/gly depletion upregulates genes related to immune cell function and inflammation at 3 dpi

To determine how dietary ser/gly alters the transcript profile during the early stages of regeneration, we performed bulk RNAseq at 3 dpi. Differential expression analysis, comparing the SG_DEP_ and SG_CNT_ groups identified 453 DEGs (311 upregulated and 142 downregulated). Enrichr analysis predicted that the top 200 DEGs had an immune cell signature (**Figure 2A**). Analyzing a subset of DEGs that are immune-related, we demonstrated that those associated with immune activation were predominantly upregulated, whereas immunosuppressive genes were downregulated in SG_DEP_ (**Figure 2B**). Together, these findings indicate that SG_DEP_ alters the immune cell transcript profile at 3 dpi.

**Figure 2:**
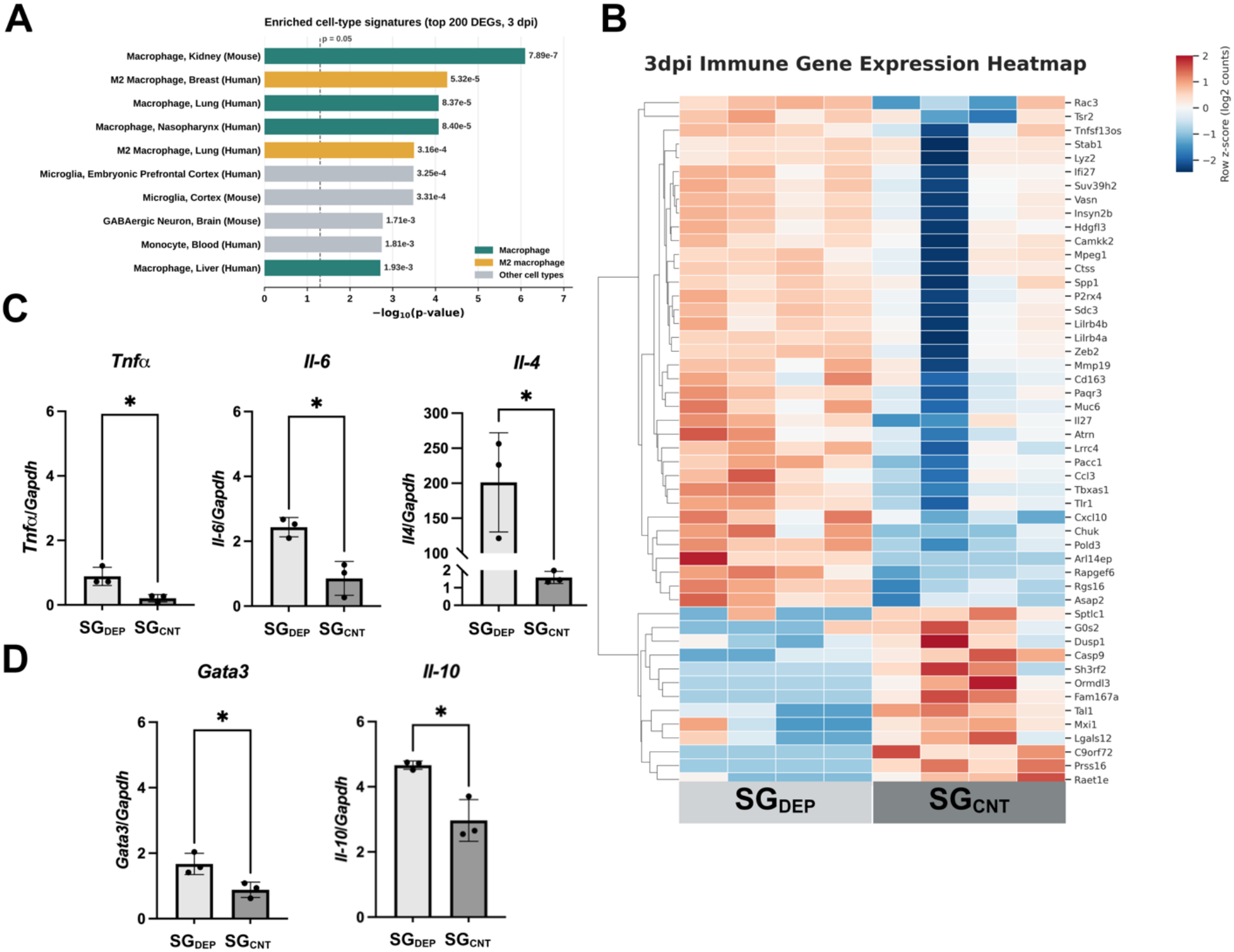
Dietary ser/gly depletion alters the expression of immune related genes in the tibialis anterior muscle at 3 days post injury. A) Enrichr cell-type enrichment analysis of the top 200 differentially expressed genes (DEGs) (p-value < 0.05) identified at 3 days post injury (dpi) between the tibialis anterior (TA) muscle of the SG_DEP_ mice and the SG_CNT_ mice (Cell Marker 2024 database), bars are ranked by −log10(p-value), with exact p-values indicated. B) Heatmap of immune-related DEGs between the SG_DEP_ and SG_CNT_ groups at 3 dpi, expressed as row-wise z-scores of log2 counts, with hierarchical clustering of genes (rows) and samples (columns; Dep 1–4, Cnt 1–4). C) *Tnfα, Il6, and Il4* expression at 3 dpi in the TA of mice fed either the SG_DEP_ or SG_CNT_ diet (n = 3/group, *indicates significant difference in cytokine expression between the SG_DEP_ and SG_CNT_ groups, p < 0.05). D) *Gata3* and *Il10* expression at 3 dpi in the TA of mice fed either the SG_DEP_ or SG_CNT_ diet (n = 3/group, *indicates significant difference in cytokine expression between the SG_DEP_ and SG_CNT_ groups, p < 0.05).

We next determined whether the immune transcript profile coincided with the expression of pro- and anti-inflammatory cytokines using qPCR. We found significantly greater expression of pro-inflammatory cytokines, *Tnfα* and *Il6,* and the anti-inflammatory cytokine, *Il4,* at 3 dpi in SG_DEP_ (**Figure 2C**). Intriguingly, *Il4* was elevated by approximately 200-fold in the SG_DEP_ mice (vs. SG_CNT_), a striking finding given that a pro-inflammatory response, and not an anti-inflammatory response, is expected at 3 dpi [8, 9]. An increase in *Il4* supports Th2-mediated M2 macrophage responses; therefore, we measured *Gata3*, a regulator of Th2 differentiation [23], and *Il10*, a marker of M2 macrophages [24]. *Gata3* and *Il10* were significantly elevated in the SG_DEP_ mice at 3 dpi (**Figure 2D**), further supporting an early anti-inflammatory response.

To determine whether this response required ser/gly depletion or reflected aging, we compared aged and young mice on the SG_CNT_ at 3 dpi. Pro-inflammatory cytokine did not differ between the young and aged SG_CNT_ mice (**Supplemental Figure 2A, 2B**). However, *Il4* expression was significantly elevated in the aged SG_CNT_ (**Supplemental Figure 2C**), indicating that advanced age alone increases *Il4,* and dietary ser/gly depletion exacerbates this increase. **Spatial transcriptomics reveals an upregulation of macrophage markers in dietary ser/gly depletion at 3 dpi.**

We next asked whether there were differences (SG_DEP_ and SG_CNT_) in macrophage specific transcripts in the area of injury. Spatial transcriptomics was used to visualize the location and transcript density of *Cd68* (pan-macrophage marker), *Cd86* (pro-inflammatory M1-macrophage marker), and *Cd163* (anti-inflammatory M2-macrophage marker). As expected, spatial analysis illustrated that the majority of macrophage transcripts were concentrated within the area of injury in both groups, identified by centralized nuclei (**Figure 3B**). Quantification within this region revealed significantly greater *Cd68* and *Cd163* transcript density in the SG_DEP_ (**Figure 3C**). *Cd86* transcript density also trended higher in SG_DEP_ (**Figure 3C**). We also identified a significantly greater CD163⁺ (M2) to CD86⁺ (M1) macrophage ratio in the SG_DEP_ mice, consistent with a shift toward an anti-inflammatory macrophage phenotype (**Figure 3C**).

**Figure 3:**
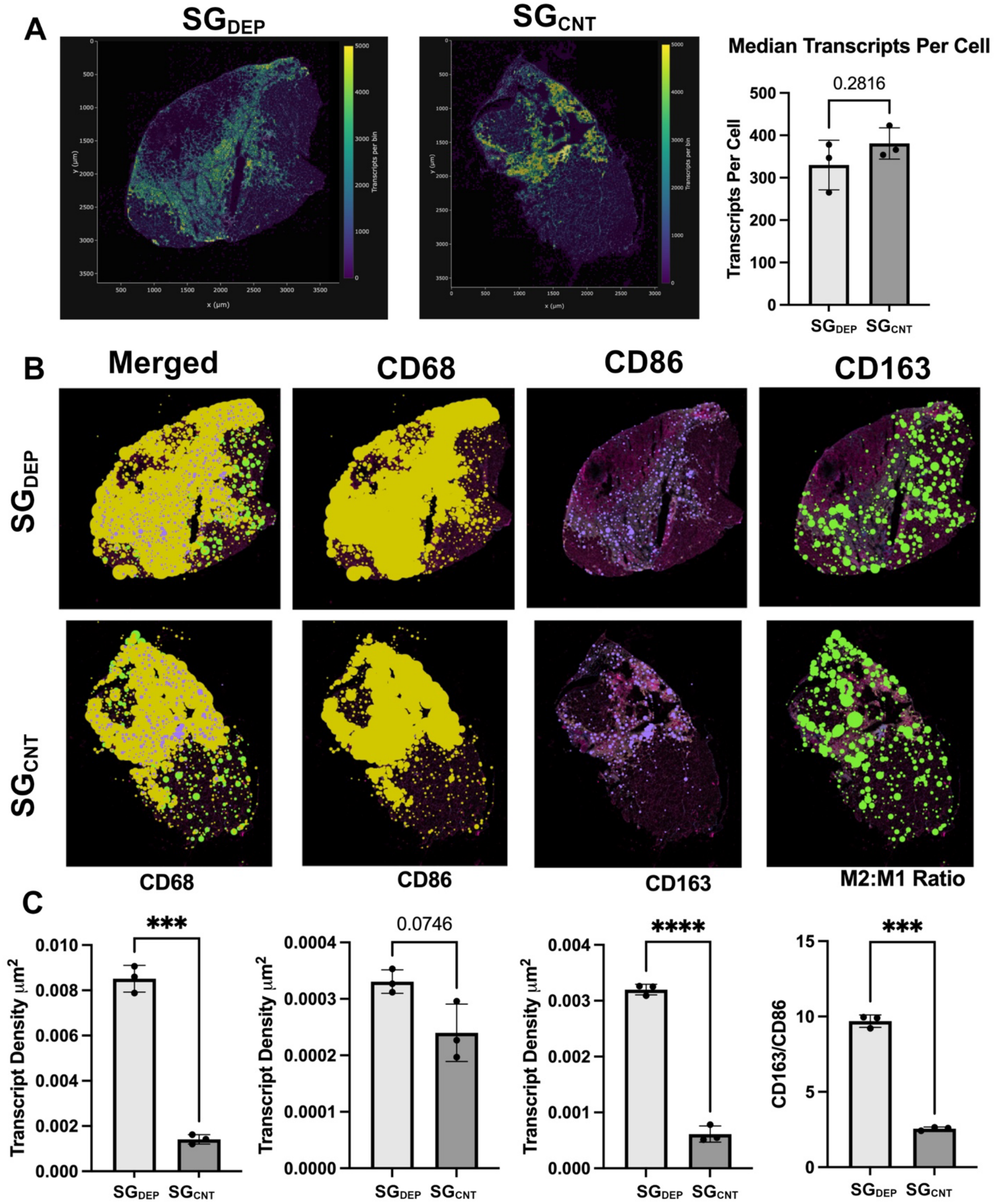
Spatial transcriptomic analysis reveals an elevation in the anti-inflammatory macrophage population in the tibialis anterior muscle with dietary ser/gly depletion at 3 days post injury. A) Visualization and quantification of transcript density in the tibialis anterior muscle (TA) for both the SG_DEP_ and SG_CNT_ diet at 3 days post injury (dpi). B) *Cd68* (pan-macrophages)*, Cd86* (pro-inflammatory macrophages), and *Cd163* (anti-inflammatory macrophages) transcript visualization in the SG_DEP_ and SG_CNT_ diet at 3 dpi. Puncta size relevant to transcript count. (*Cd68 –* yellow, *Cd86 –* purple, *Cd163 –* green). C) Quantification of *Cd68*, *Cd86*, and *Cd163* transcript density in the area of injury in both the SG_DEP_ and SG_CNT_ diet at 3 dpi. (n = 3/group, ***indicates significant difference in transcript density between the SG_DEP_ and SG_CNT_ groups, p < 0.001, ****indicates significant difference in cytokine expression between the SG_DEP_ and SG_CNT_ groups, p < 0.0001).

### Ser/Gly availability alters CD68+ macrophage quantity after injury

Given the increased expression of macrophage-associated transcripts and cytokines at 3 dpi, which promote recruitment of circulating macrophages, we quantified CD68⁺ macrophages by immunofluorescence at 5 dpi and identified the significantly more CD68⁺ macrophage in SG_DEP_ (**Figure 4A, B**), consistent with the heightened immune and inflammatory responses observed at 3 dpi.

**Figure 4:**
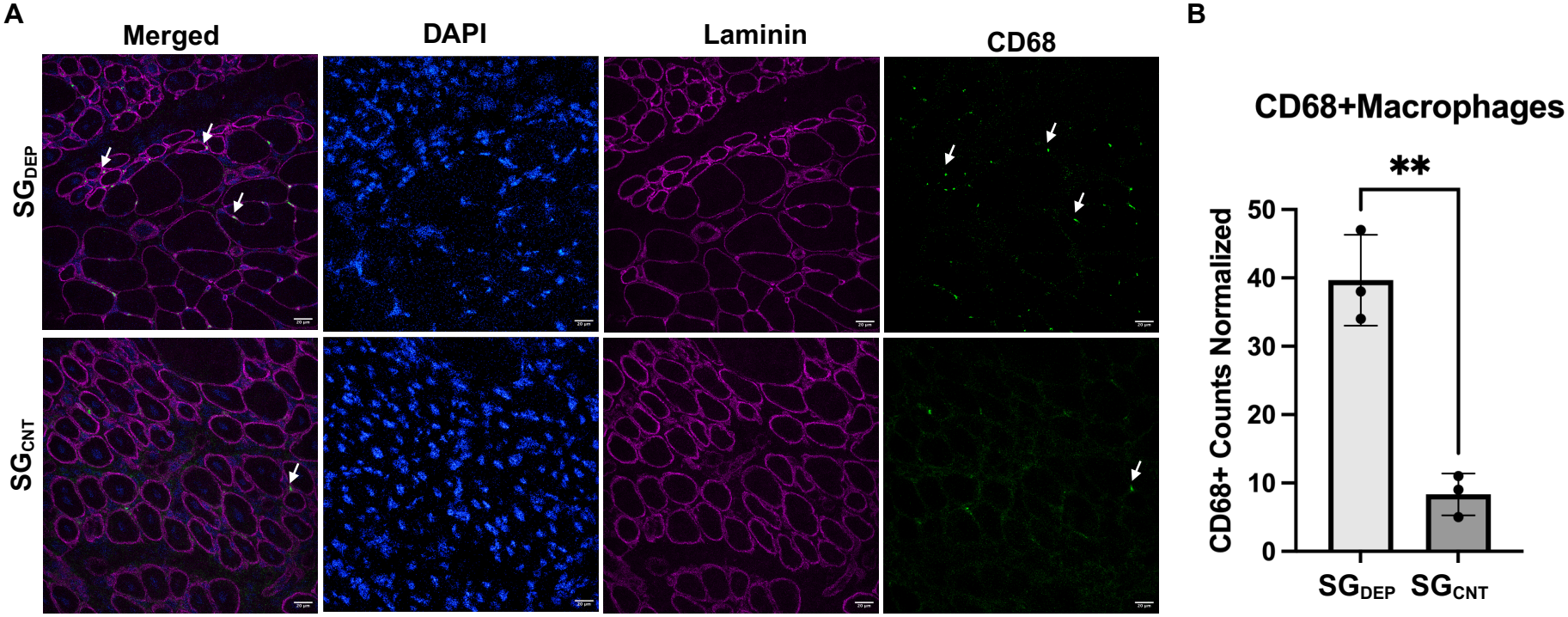
Dietary ser/gly availability impacts CD68+ macrophage infiltration in the tibialis anterior muscle at 5 days post injury. A) Representative images of the tibialis anterior (TA) cross sections at 5 days post injury (dpi) stained for DAPI, laminin, and CD68+ macrophages imaged at 60x magnification. (DAPI – blue, laminin – purple, CD68 – green). Representative images adjusted for visualization. B) Quantification of the number of CD68+ macrophages in the TA cross sections at 5 dpi in either the SG_DEP_ or SG_CNT_ diet. (n = 3/group, **indicates significant difference in CD68+ macrophages between the SG_DEP_ and SG_CNT_ groups, p < 0.01).

### Dietary ser/gly depletion induces an immunosuppressive phenotype prior to injury

Having established that SG_DEP_ impacts the immune and inflammatory responses during the early muscle regeneration, we next investigated whether these effects were evident prior to injury. We quantified the expression of both pro- and anti-inflammatory cytokines in skeletal muscle prior to injury (0 dpi). We found that *Tnfα, Il6,* and *Il4* expression were reduced in the SG_DEP_ (**Figure 5A-5C**). We did not observe significant differences in cytokine expression in aged SG_CNT_ mice compared to young SG_CNT_ mice at 0 dpi (**Supplemental Figure 3A-3C**). Collectively, these findings suggest an immunosuppressive immune milieu in skeletal muscle prior to injury the SG_DEP_.

**Figure 5:**
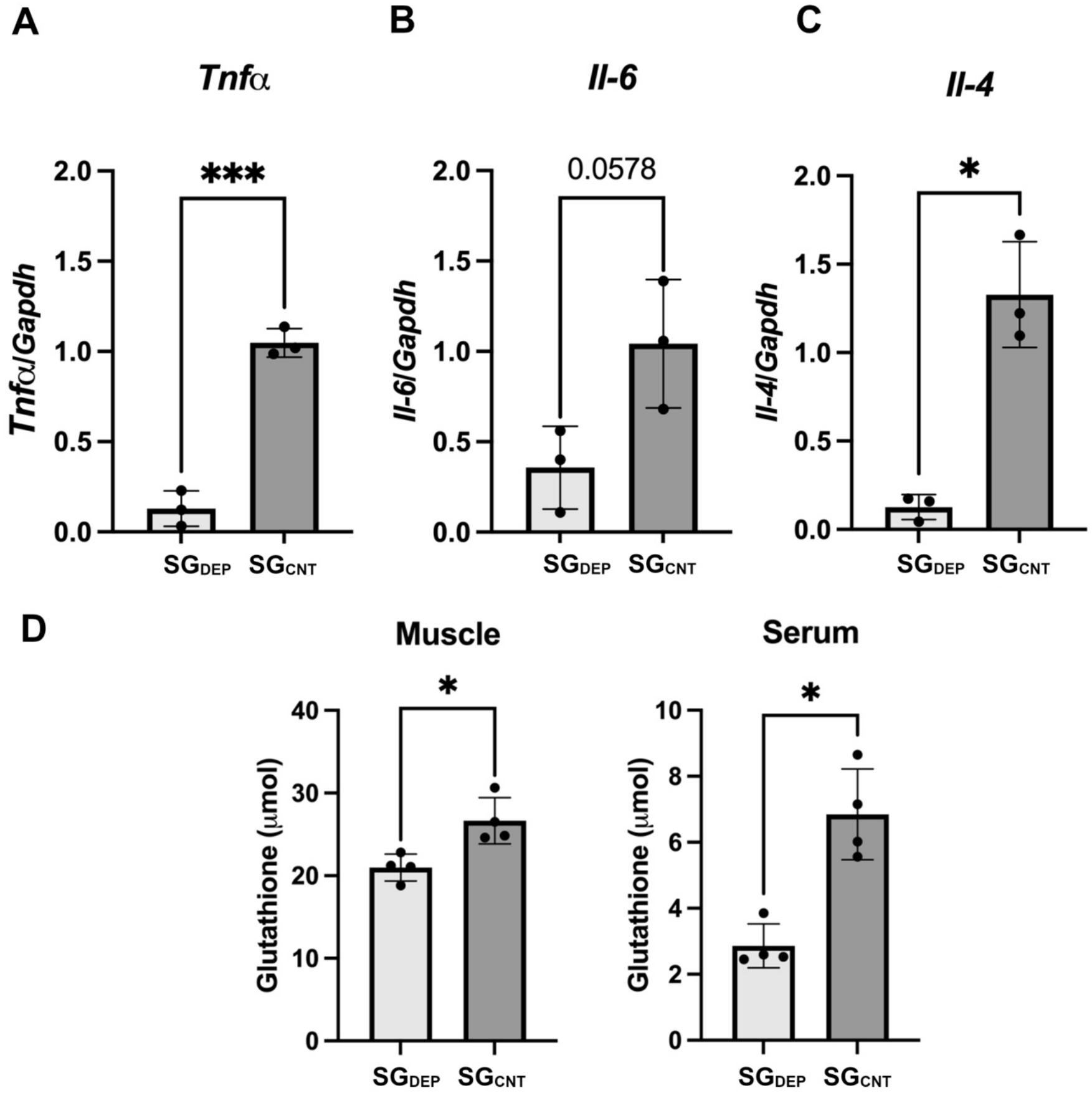
Dietary ser/gly depletion reduces both cytokine expression and total glutathione levels prior to injury. A) *Tnfα* expression at 0 dpi in the tibialis anterior (TA) of mice fed either the SG_DEP_ or SG_CNT_ diet. (n = 3/group, ***indicates significant difference in *Tnfα* expression between the SG_DEP_ and SG_CNT_ groups, p < 0.001). B) *Il6* expression at 0 dpi in the TA of mice fed either the SG_DEP_ or SG_CNT_ diet. (n = 3/group). C) *Il4* expression at 0 dpi in the TA of mice fed either the SG_DEP_ or SG_CNT_ diet. (n = 3/group, *indicates significant difference in *Il4* expression between the SG_DEP_ and SG_CNT_ groups, p < 0.05). D) Total glutathione levels in the TA muscle and serum at 0 dpi of mice fed either the SG_DEP_ or SG_CNT_ diet. (n = 4/group, *indicates significant difference in total glutathione levels between the SG_DEP_ and SG_CNT_ groups in the skeletal muscle and serum, p < 0.05).

### Dietary ser/gly availability alters whole body and skeletal muscle glutathione levels prior to injury

Prolonged glutathione deficiency is associated with immunosuppression [25], and we previously demonstrated that ser/gly depletion reduces glutathione levels *in vitro [14]*. To determine whether this phenotype persists *in vivo*, we quantified glutathione levels prior to injury. SG_DEP_ exhibited significantly lower glutathione levels in both the TA and serum compared with the SG_CNT,_ suggesting that four weeks of dietary ser/gly depletion is sufficient to reduce glutathione levels (**Figure 5**). Together with reduced cytokine expression, these data are consistent with a more immunosuppressive environment prior to injury in the SG_DEP_.

### Dietary ser/gly availability does not alter cytokine levels at 14 dpi

Having established that SG_DEP_ enhances the inflammatory response during the early stages of regeneration, we next investigated whether this phenotype persisted during the later stages of tissue repair. qPCR revealed that the elevation of *Tnfα*, *Il6*, and *Il4* observed in the SG_DEP_ group during early regeneration was transient, with transcript levels returning to those observed in the SG_CNT_ group by 14 dpi (**Figure 6A–C**).

**Figure 6:**
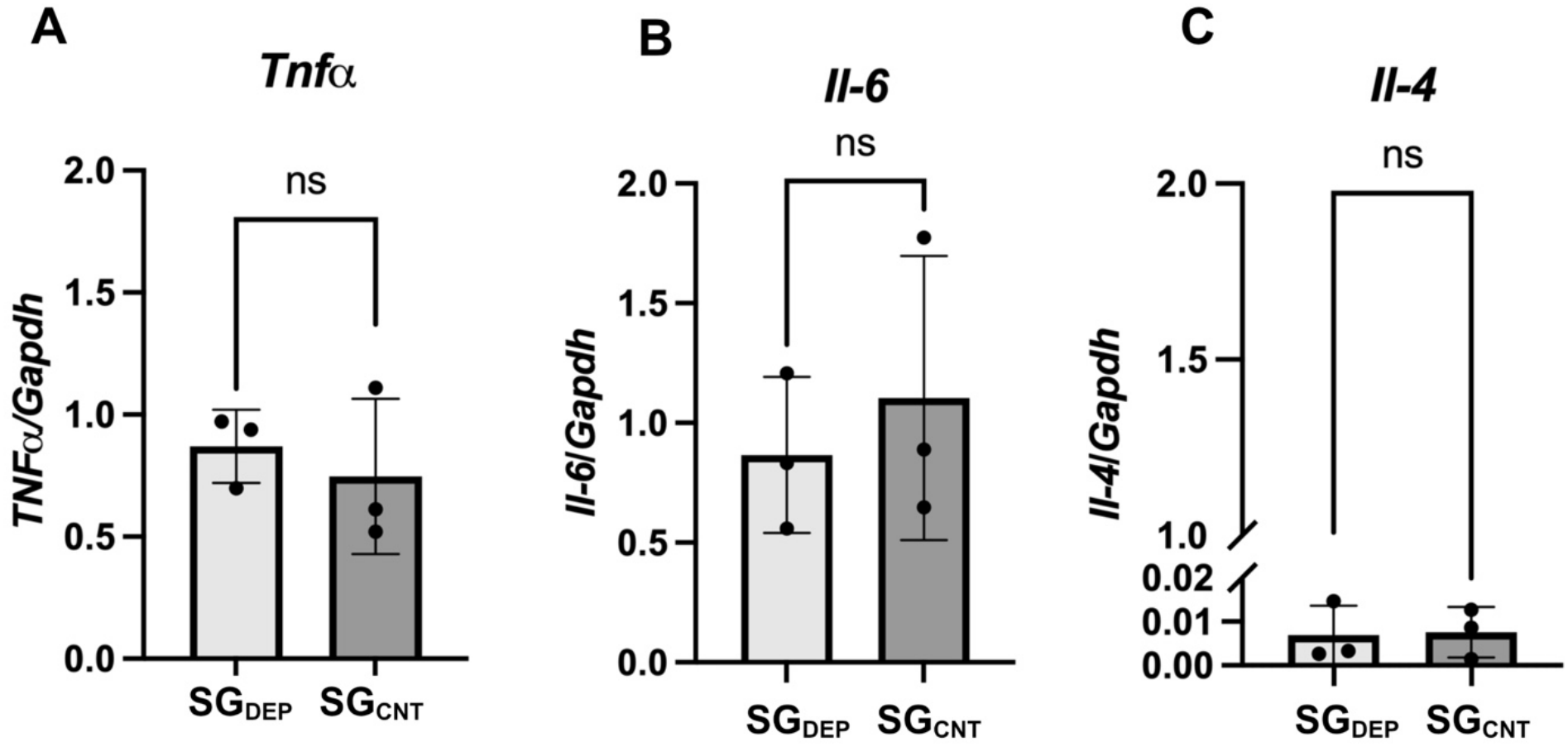
Dietary ser/gly availability does not alter cytokine expression in the tibialis anterior muscle at 14 days post injury. A) *Tnfa* expression at 14 days post injury (dpi) in the tibialis anterior muscle (TA) of mice fed either the SG_DEP_ or SG_CNT_ diet. (n = 3/group, ns indicates no significance). B) *Il6* expression at 14 dpi in the TA of mice fed either the SG_DEP_ or SG_CNT_ diet. (n = 3/group, ns indicates no significance). C) *Il4* expression at 14 dpi in the TA of mice fed either the SG_DEP_ or SG_CNT_ diet. (n = 3/group, ns indicates no significance).

### Analysis of human DMD skeletal muscle reveals macrophage-associated and glutathione biosynthesis gene expression changes similar to dietary ser/gly restriction

Intriguingly, the phenotype we previously reported following dietary ser/gly depletion shares several characteristics with DMD, including increased intermyofiber adipocytes and altered inflammatory response [14, 26–28]. Previous studies demonstrated that gly supplementation slows the progression of the DMD pathological phenotype by reducing inflammation [29]. To further investigate the relationship between ser/gly availability and DMD, we analyzed a publicly available gene expression dataset and identified a similar pattern of macrophage-associated genes in patients with DMD, including significantly elevated expression of *CD68* and *CD163* (**Figure 7A, 5C**). Consistent with our findings in the SG_DEP_ group, *CD86* expression was not significantly different between patients with DMD and individuals without DMD (**Figure 7B**). Next, we examined glutathione synthesis transcripts. We found that DMD muscle had a significant downregulation in cystathionine γ-lyase (*CTH)* and glutamate-cysteine ligase (*GCLC)*, two key enzymes in glutathione biosynthesis (**Figure 7E, 7F**). Decreased *GCLC* expression is directly associated with lower glutathione levels and greater DMD severity [30]. While we cannot infer that reduced glutathione, elevated *CD68* and *CD163* levels, or adipocyte accumulation is related to lower ser/gly availability in DMD, it does support our findings through association.

**Figure 7:**
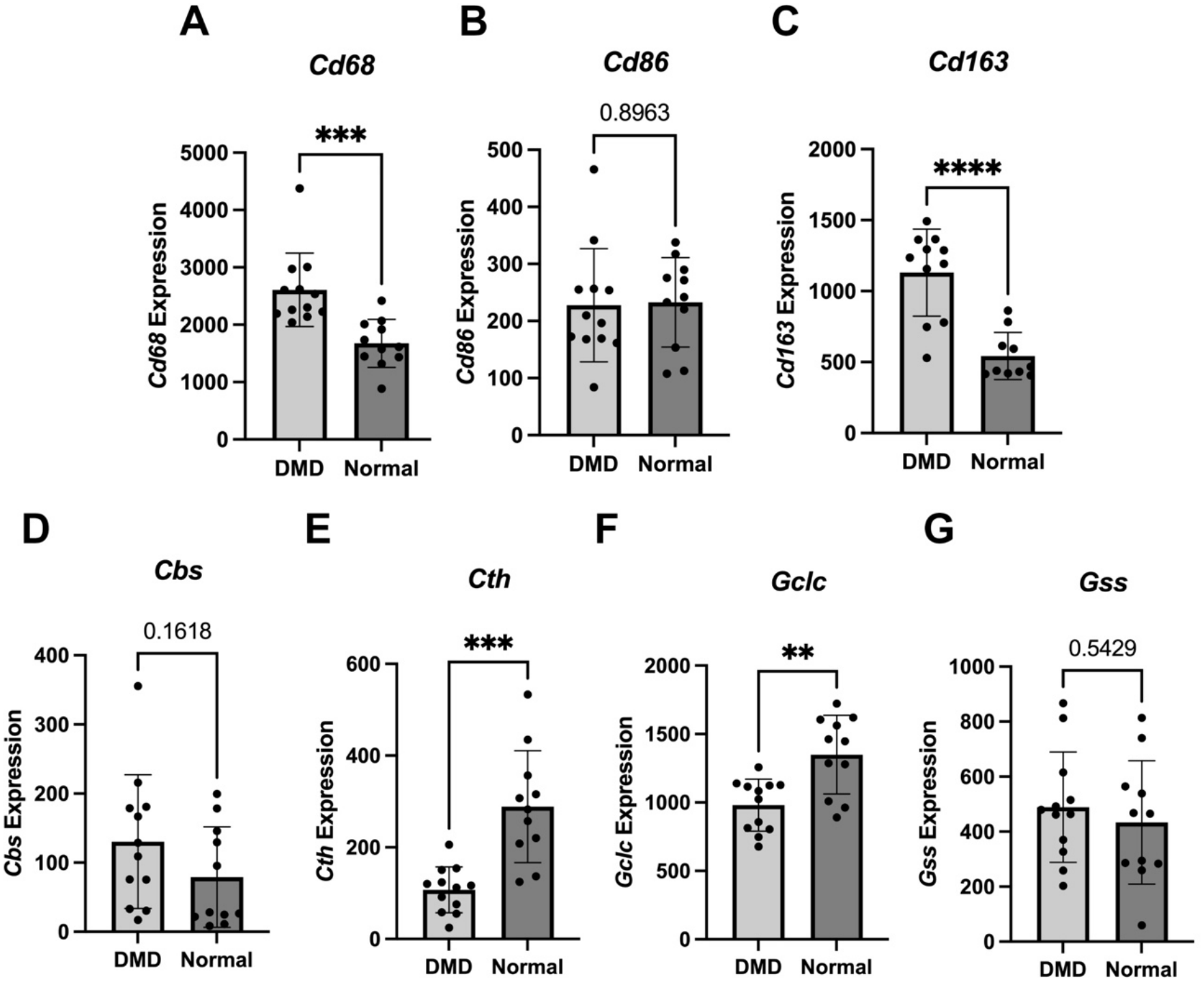
Patients with DMD have upregulated anti-inflammatory macrophage expression and downregulated expression of glutathione biosynthesis pathway genes in the quadricep compared to unaffected skeletal muscle. A) A publicly available human microarray dataset was used to quantify *CD68* (pan-macrophage) expression in the skeletal muscle of DMD patients compared to unaffected skeletal muscle. (n = 12/group, ***indicates significant difference in *Cd68* expression between the SG_DEP_ and SG_CNT_ groups, p < 0.001). B) *CD86* (pro-inflammatory macrophage) expression in the skeletal muscle of DMD patients compared to unaffected skeletal muscle. (n = 12/group). C) *CD163* (anti-inflammatory macrophage) expression in the skeletal muscle of DMD patients compared to unaffected skeletal muscle. (n = 12/group, ****indicates significant difference in *Cd163* expression between the SG_DEP_ and SG_CNT_ groups, p < 0.0001). D) Cystathionine beta-synthase (*CBS)* expression in the skeletal muscle of DMD patients compared to unaffected skeletal muscle. (n = 12/group). E) Cystathionine gamma-lyase (*CTH)* expression in the skeletal muscle of DMD patients compared to unaffected skeletal muscle. (n = 12/group, ***indicates significant difference in *Cth* expression between the SG_DEP_ and SG_CNT_ groups, p < 0.001). F) Glutamate-cysteine ligase (*GCLC)* expression in the skeletal muscle of DMD patients compared to unaffected skeletal muscle. (n = 12/group, **indicates significant difference in *Gclc* expression between the SG_DEP_ and SG_CNT_ groups, p < 0.01). G) Glutathione synthetase (*GSS)* expression in the skeletal muscle of DMD patients compared to unaffected skeletal muscle. (n = 12/group)

## Discussion

This study identified that ser/gly depletion alters the immune response prior to and during early regeneration. Further, we demonstrated that ser/gly depletion reduces endogenous glutathione availability, which is a likely cause of dysregulated cellular responses. These findings build on previous work showing that circulating and skeletal muscle ser/gly availability is reduced in older adults (humans and mice) [14, 31–33], and that dietary ser/gly is required for muscle stem cell proliferation and regeneration in aged mice [14].

Aged skeletal muscle is reported to have a dysregulated immune response following injury, although the degree varies. Some report delayed macrophage infiltration or a delayed switch from pro- to anti-inflammatory macrophages [34, 35], whereas others report a blunted pro-inflammatory response with enhanced M2 macrophage recruitment and IL-10 expression [36, 37]. Our findings with SG_DEP_ resemble the latter, showing an anti-inflammatory signature at 3 dpi, with elevated *Il4, Il10,* and *Gata3* and greater *Cd68* and *Cd163* expression. Because M1 macrophages normally predominate at 3 dpi and the M2 transition occurs later [9, 38], this may reflect premature activation of the reparative phase. Aged SG_CNT_ mice also had higher *Il4* than young SG_CNT_ mice, and ser/gly depletion increased it further, suggesting that ser/gly depletion may exacerbate an age-related shift toward anti-inflammatory signaling.

Aging is typically associated with elevated basal inflammation (i.e., chronic inflammation) [36, 39]. In contrast, prior to injury, the SG_DEP_ mice exhibited reduced *Tnfα*, *Il6,* and *Il4* expression, suggesting that dietary ser/gly depletion does not simply amplify age-related inflammation but induces an immunosuppressive phenotype. Interestingly, the immunosuppressive phenotype contrasts with a heightened immune response following injury, suggesting that dietary ser/gly depletion lowers basal immune function while simultaneously priming the tissue environment for an extreme immune response to injury [40].

Our findings may be driven by lower glutathione levels observed in the SG_DEP_; prolonged glutathione deficiency is linked to immunosuppression [41]. Glutathione levels generally decline with aging, matching with an increase in inflammation [42]. Previous studies demonstrated that supplementing glycine and N-acetylcysteine (GlyNAC, a bioavailable glutathione), in older adults, restores glutathione levels and lowers IL-6 and Tnfα [43, 44]. GlyNAC supplementation may be a viable way to combat the negative effects of age-related ser/gly depletion. Together immunosuppression and lower glutathione levels suggest that ser/gly depletion disrupts immune homeostasis.

Muscle from DMD patients showed a macrophage-associated expression pattern similar to aged SG_DEP_ mice, with elevated *CD68* and *CD163* expression [45, 46]. The DMD muscle also had reduced expression of the glutathione biosynthesis genes, *CTH* and *GCLC.* These results are consistent with reduced transsulfuration pathway activity and lower glutathione in DMD [47]. This contrasts with the compensatory upregulation of these genes, despite lower levels, we previously reported with ser/gly depletion, and may reflect the chronic nature of DMD [14]. Lower glutathione is directly linked to greater DMD severity [48]. Although these data are correlative, the shared macrophage signature and altered glutathione biosynthesis suggest that impaired antioxidant defense and immune dysregulation may underlie both conditions, and that reduced ser/gly availability may contribute to immune dysregulation in DMD.

Collectively, this study emphasizes that dietary ser/gly availability regulates the immune response prior to and during early regeneration, and that depleting ser/gly in aged mice did not simply amplify the age-related response. Rather than the elevated baseline inflammation reported in aged muscle, we observed an immunosuppressive phenotype with lower glutathione, followed by an early, anti-inflammatory-skewed response to injury [39]. The similarities between the SG_DEP_ mice and DMD patients suggest that ser/gly availability may contribute to inflammatory dysfunction in chronic muscle disease. Together with our previous findings that depletion impairs regeneration in aged mice, these data suggest that ser/gly is required for maintaining immune cell composition and inflammation during early regeneration [14].

## Acknowledgments

We are thankful for the assistance from the UAB Flow Cytometry and Single Cell Core Facility for the Xenium spatial transcriptomics system and acknowledge its support from the Center for AIDS Research (AI027767), the O’Neal Comprehensive Cancer Center (CA013148), and the Shared instrument grant (S10OD032296). As well as the Translational Genomics Institute for performing the bulk RNA sequencing. We are thankful for the assistance from the UAB Animal Resources Program.

## Data availability

The bulk RNAseq dataset generated by this study will be available in the NCBI Gene Expression Omnibus database following publication. Additional data supporting the findings described in this article are available upon request.

