## Supplemental Figures for "Dietary serine and glycine depletion alters aged skeletal muscle macrophage composition during early regeneration"

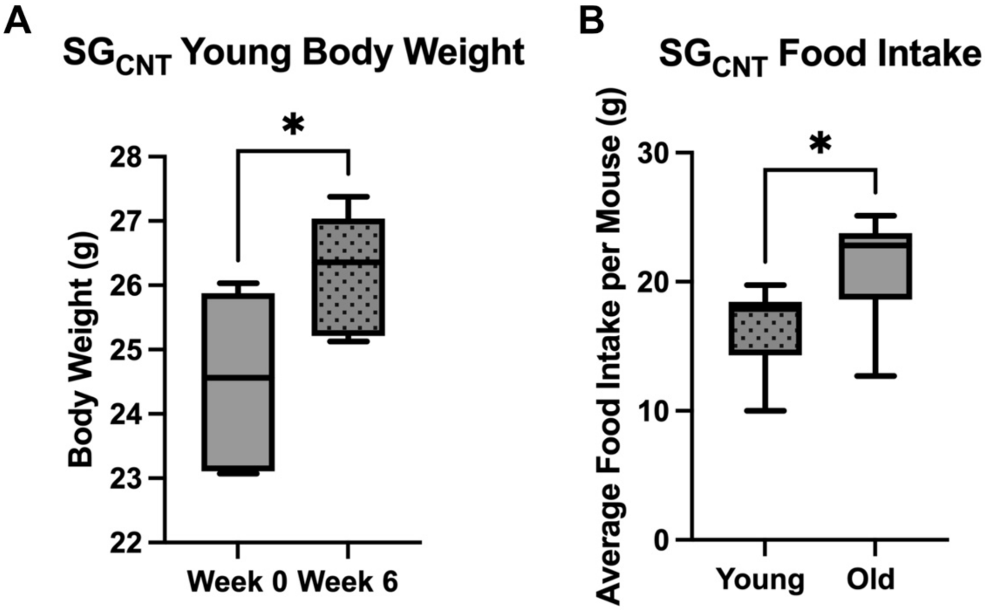


**Supplemental Figure 1:** Young mice fed the $SG_{CNT}$ diet gain weight over the 6-week intervention. A) Body weight at week 0 compared to week 6 in the young (4 – 6 mo) mice fed the $SG_{CNT}$ diet. (*indicates significant difference between body weight at 0 and 6 weeks, $p < 0.05$, ns indicates not significant).

B) Average food intake per mouse in the young mice fed the $SG_{CNT}$ diet compared to the aged (20-22 mo) mice fed the $SG_{CNT}$ diet. (*indicates significant difference in food intake between the young and old mice, $p < 0.05$, ns indicates not significant).

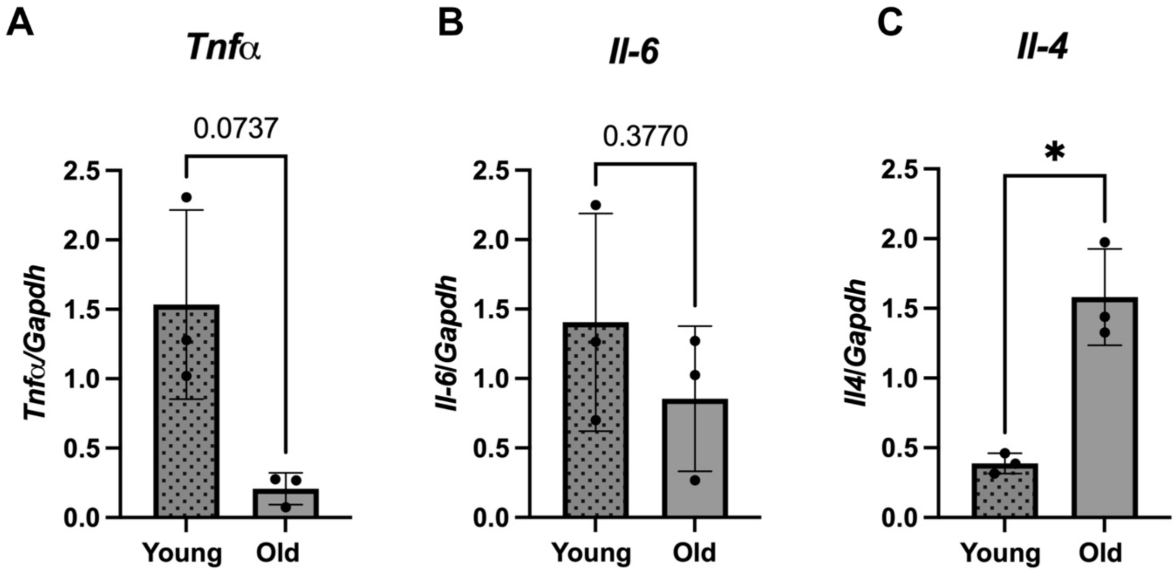


**Supplemental Figure 2:** Older mice have greater *Il4* expression compared to young mice in the tibialis anterior muscle at 3 days post injury.

A) *Tnfα* expression at 3 days post injury (dpi) in the tibialis anterior (TA) of either the young or old mice fed the $SG_{CNT}$ diet. (n = 3/group).

B) *Il6* expression at 3 dpi in the TA of either the young or old mice fed the $SG_{CNT}$ diet. (n = 3/group).

C) *Il4* expression at 3 dpi in the TA of either the young or old mice fed the $SG_{CNT}$ diet. (n = 3/group, *indicates significant difference in *Il4 expression* the young and old mice, $p < 0.05$).

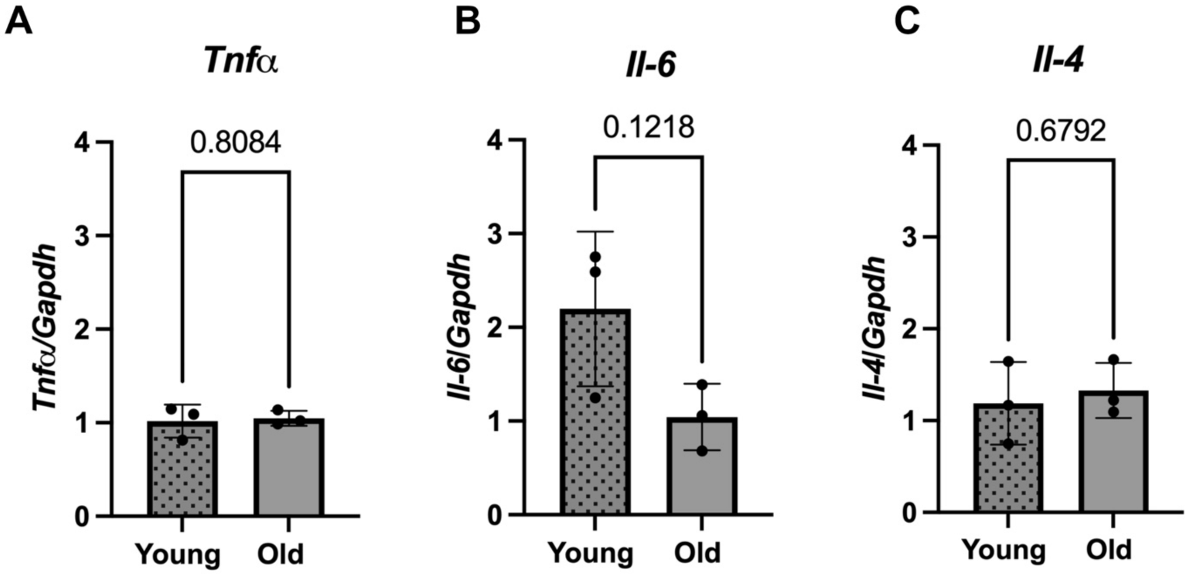


**Supplemental Figure 3:** Age does not impact cytokine expression prior to injury in the tibialis anterior muscle.

A) *Tnfα* expression at 0 days post injury (dpi) in the tibialis anterior (TA) of either the young or old mice fed the $SG_{CNT}$ diet. (n = 3/group).

B) *Il6* mRNA expression at 0 dpi in the TA of either the young or old mice fed the $SG_{CNT}$ diet. (n = 3/group).

C) *Il4* mRNA expression at 0 dpi in the TA of either the young or old mice fed the $SG_{CNT}$ diet. (n = 3/group).
